# A novel subset of human memory CD4 T cells associated with chronic Cytomegalovirus infection revealed by Multi-SOPHE clustering of 18-colour flow cytometry data

**DOI:** 10.64898/2026.12.03.771230

**Authors:** Lucy Conran, Inge Koch, Berwin A Turlach, John Zaunders

## Abstract

We have developed the novel Multi-SOPHE (Second-Order Polynomial Histogram Estimator) statistical approach to improve direct multidimensional statistical comparisons of two or more individual, very high parameter flow cytometry datasets, such as from different patient subgroups. The Multi-SOPHE statistical approach first uses our SOPHE algorithm to jointly and reproducibly cluster high parameter data from two different data files, allowing calculation of differences between the two sets of clustered subpopulations, across the large number of dimensions. We then systematically calculate which subset of combinations of parameters shows the greatest difference between data files from different patients. The reduced set of parameters in turn allows expert inspection and manual gating of a much more manageable subset of variables.

We demonstrate how Multi-SOPHE identified differences in CD4 T cells in peripheral blood mononuclear cells (PBMC), comparing healthy adults with or without Cytomegalovirus (CMV) infection, respectively. The top 8 parameters identified by Multi-SOPHE as maximizing the difference between clusters in the two subject categories then revealed a previously unrecognized predominant subset of CMV antigen-specific cytotoxic CD4 T cells in blood.

The Multi-SOPHE approach, combining algorithmic clustering with pre- and post-supervised manual gating, is scalable for very high parameter flow cytometry, for which full manual inspection is unfeasible.

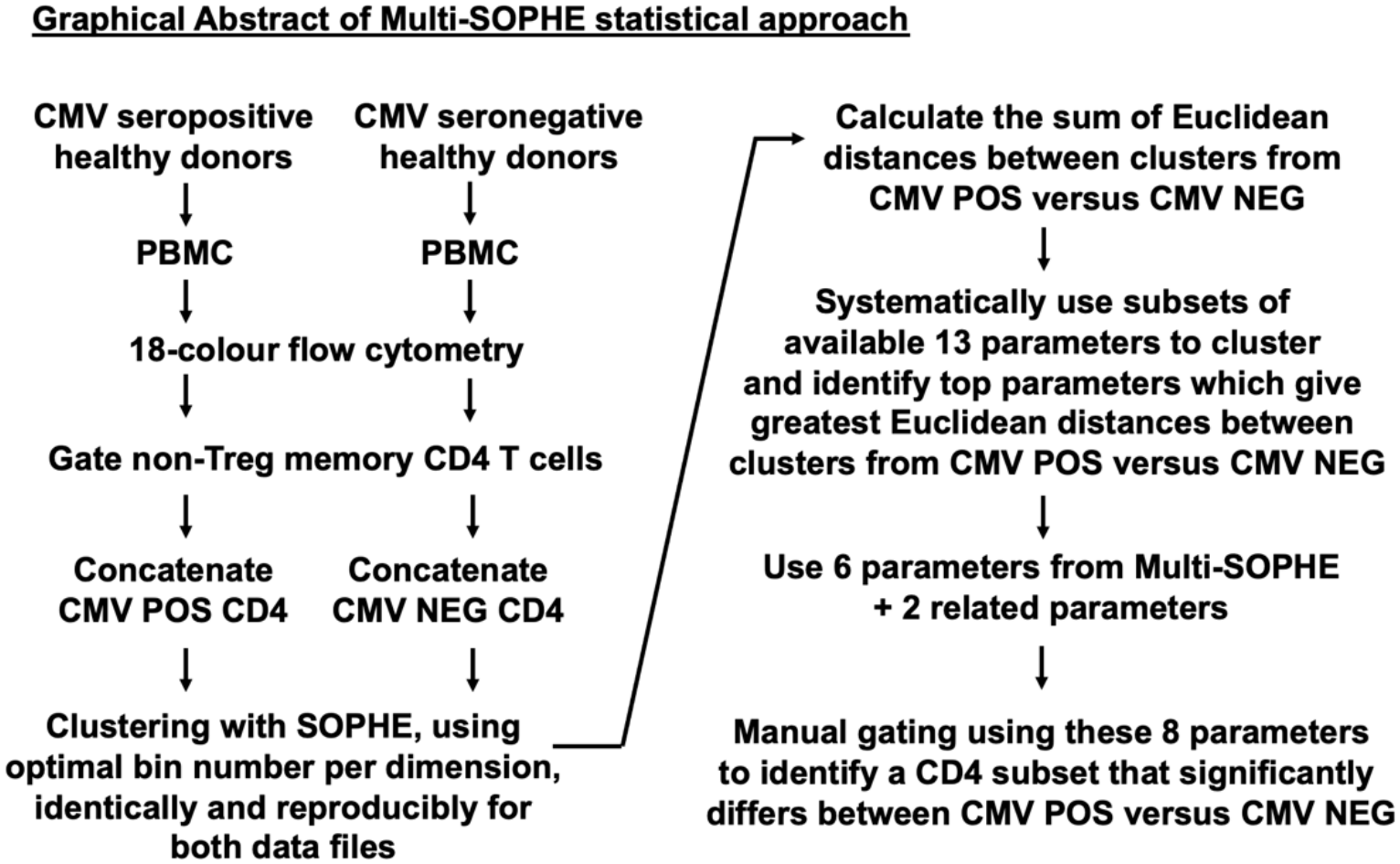

## INTRODUCTION

There has been a dramatic effect of increasing dimensions in flow cytometry data as more complex flow cytometers have become available, leading to improved identification of important subsets of immune cells in blood and tissues using a greater number of specific monoclonal antibodies (1). In one example, we have described the previously unknown extensive heterogeneity of the target cells for HIV-1 infection, namely CCR5+ CD4 T cells, using 20 colour flow cytometry (2). However, this accelerating complexity creates a crucial need for algorithms to help understand the data, as manual gating of all subsets is no longer feasible.

There are many methods of either clustering, parameter reduction or machine learning currently used in flow cytometry data analysis (3, 4). In many high parameter flow cyometry studies, the aims are not just to analyse the underlying subset distribution of cells in each individual file, but to then allow comparisons such as between healthy individuals and disease conditions, or different treatments, or changes over time. Statistical clustering is therefore an obvious candidate for the objective identification of, and comparisons between, cell subpopulations, to assign cells with similar characteristics to the same cluster, or to identify new biologically relevant clusters.

Clustering methods divide along *parametric* v *non-parametric* lines (3). Parametric (or ‘model-based’) clustering approaches assume that the data are drawn from a specific known statistical distribution, and usually a mixture of normal or t-distributions. Examples of these methods are FLAME (5) and flowClust (6). However, parametric clustering in flow cytometry analysis, still presents difficulties, namely: (i) the non-normality of cell subpopulations, (ii) the multi-sample nature of flow cytometry datasets, (iii) the absence of a known number of populations, or clusters, and (iv) the imbalance between the relative sizes of cell subpopulations (3). flowMerge was a subsequent adaptation of flowClust to accommodate concave populations (7), but Finite Mixture Models (5, 8) and Expectation Maximisation (9) all require user specification of k, the number of clusters, prior to analysis.

Non-parametric clustering approaches do not make assumptions about the distribution of the data. Examples include K-means (10) such as used in flowMeans (11), and Hierarchical clustering (12), which again require user specification of k. Other approaches such as kernel density and density-based clustering rely on the mode as the building block of the analysis, which arguably provides more accurate representation of clusters in flow cytometry data. However, as the number of parameters increases, many of these density-based methods become computationally less efficient and they do not traditionally scale well to higher dimensions. Recent advances in this area include a DBSCAN for higher dimensions (13).

Alternatively, there are many parameter reduction methods currently available, which are broadly categorised into either supervised or unsupervised methods, according to whether the data has a ground truth label or class associated with it (14). Methods of ‘semi’ or ‘weakly’ supervised parameter selection have also been developed, that rely on both labelled and unlabelled data (15). Flow cytometry data typically has no labels or classes assigned and therefore unsupervised methods are appropriate to flow cytometry data.

There is a distinction between parameter *reduction* and *selection*. Rather than select from the original parameters, parameter *reduction* relies on linear or non-linear transformation of the original set of ***d*** parameters into a smaller set of parameters (also called *features*). Examples include Principal Component Analysis and Factor Analysis (14). These methods are less useful when interpretability is important to identify which biomarkers discriminate between the cohorts, as the reduced set of parameters is not identifiably contained within the original set of parameters or biomarkers.

Unsupervised parameter *selection* methods are broadly categorised into ‘Filter’, ‘Wrapper’ and ‘Hybrid’ methods (16, 17). Filter methods select parameters based on characteristics of the primary dataset, and wrapper methods evaluate the application of a model with parameter subset combinations, which are evaluated and ranked according to a model performance score. This comprehensive search of the parameter space can have a high computational cost. Hybrid methods combine aspects of a filter and a wrapper method, seeking to find a compromise between efficiency and effectiveness (18).

Supervised machine learning (SML) methods are increasingly being used in flow cytometry analysis and these methods also sit within the non-parametric world. As with parameter selection, methods can be categorised according to whether the category label is known (4), into supervised methods (which include Neural Networks and Support Vector Machines), and unsupervised methods (which include K-means (14), UMAP (19) and t-SNE (20)), with ‘weakly’ or ‘semi’ supervised methods sitting in between the two. With regard to unsupervised methods (such as our proposed method), it has been proposed that there is no current ‘gold standard’ for defining populations (4).

Methods of analysis used in flow cytometry analysis include dimension reduction methods, such as UMAP and t-SNE which visualize d-dimensional data in 2-dimensionsal scatter plots. Methods such as FlowSOM (21) and PhenoGraph (22) couple dimension reduction with colour coding to indicate an association between ‘similar’ cells. These methods can be useful in identifying subpopulations, however: (i) not all subpopulations are visually distinct when visualising high dimensional data in only two dimensions (22); (ii) they are not reliably reproducible due to randomisation inherent in the algorithms; and (iii) this lack of reproducibility inhibits comparison across samples.

A method that incorporates information from more than one dataset to compare samples or cohorts is the quadratic form, (23), a quantitative metric to calculate the difference between flow cytometry sets of data. Although many computational methods have been developed that focus on identifying cell populations in individual samples, very few have addressed how the identified cell populations can be matched across samples (24). Therefore, ‘FlowMap-FR’ was proposed, as a method of mapping cell populations across flow cytometry sets of data (24). The Wasserstein metric (also called the earthmover’s distance (EMD), (25) estimates the difference between two flow cytometry histograms. It is a measure of the distance between two probability distributions over a region.

These methods do not seek to assist the user in discovering how subpopulations differ between cohorts, in particular, which parameters are most important to these differences. Few studies have used a joint clustering approach to directly, automatically match clusters across samples (3). Pyne and colleagues have extended use of their original Finite Mixture Model approach to jointly clustered batches of individual samples (26) by using a second level of analysis constructing an overall batch template with the aim of improving sample classification in large cohorts. In that study, the identified differences were related to skewness of combinations of markers rather than the identification of any classifying discreet subset which is typically the aim of high parameter immunophenotyping studies. In another study, Dundar and colleagues (27), recognizing that meta-clustering of pooled data may be adversely affected by noise generated in flow cytometry measurements, showed that joint clustering can be improved by incorporating allowance for random effects by using probabilistic sampling techniques. Again, the approach was to automatically determine underlying global structure and match clusters, using all parameters, and its aim was to identify possible anomalous subpopulations compared to a cohort of normal samples, but was only tested up to 5 parameters (27).

Altogether, during our review, no computational non-parametric subset selection method directly selected parameters, from very high parameter data, based on differences in clusters between two datasets or cohorts. In contrast, we hypothesized that effective parameter selection, based on reproducible joint cluster differences, could lead to identification of subsets that are clearly different between patient groups, when provided to experts, for example, who have themselves curated the much larger list of parameters being studied, based on immunobiology, in a discovery study.

We previously described a data-driven, reproducible and highly efficient density-based clustering method for high parameter flow cytometry data, SOPHE (second-order polynomial histogram estimator) (28, 29). We now describe a new joint clustering analysis, the Multi-SOPHE approach (30), based on the previous SOPHE method, that directly compares complex clusters in flow cytometry data between different individual samples or cohorts and can then be used to select a subset of parameters that differentiates most between the cohorts.

We first demonstrate that this approach, at low dimension number, readily shows the differences in T cells in blood samples from individuals with untreated HIV-1 infection, compared to individuals without HIV-1 infection, showing the expected inversion of CD4 and CD8 proportions following HIV-1 infection (31).

We then investigated changes in memory CD4 T cell subsets associated with Cytomegalovirus (CMV) infection in healthy adults, using 18-colour flow cytometry data. CMV establishes a chronic infection with a prevalence of approximately 60% in healthy adults in Australia (32) and results in well-described large changes in CD8 T cells subsets (reviewed in (33, 34)), since memory T cells responsive to CMV are very large, compared to responses to other common viral antigens (35). Therefore, we have extended this to a comparison of CD4 T cells in blood samples from healthy adults with and without CMV infection, to confirm the applicability of our Multi-SOPHE approach to 18-colour data.

Thus Multi-SOPHE identified 6 out of the 13 dimensions (remaining after already manually gating non-Treg memory CD4 T cells (2)), that were then combined with 2 related parameters for further bi-variate manual gating. This approach of using expert gating before and after systematic calculations of joint reproducible cluster differences led to identification of a subset of CD4 T cells, not previously described, associated with chronic CMV infection in healthy adults.

## METHODS

### Multi-SOPHE

The first step of Multi-SOPHE is to create clusters in multiple flow cyometry datasets under consideration, as previously described (36), importantly using the following settings to share between these datasets simultaneously: (i) the threshold to cut-off bins with below threshold no. of cells in them; (ii) a common range R which we then scale to [0,1]; and (iii) the optimal number of bins (determined with SOPHE).

Once the clusters in both data files are defined using the same bins, we can then calculate the differences using one of a range of available measures (30). The measure used in this analysis we call ‘**dist l_2_’** and is described in Appendix A, The differences between cluster patterns, allowing direct comparison between cohorts, are then calculated across the full range of possible combinations of the different parameters. These novel calculations then allow rankings of which combination of up to 8 parameters account for the maximum differences between different cohorts, which can then be further investigated (30).

### Creating Clusters with SOPHE

Biological marker intensities occur along a continuous scale. In statistics, the ‘mode’ is defined as the most frequently occurring member of a given set, but this concept does not make sense when we work with continuous scale, as there may be many observations in each parameter that are very close together, but none of precisely the same value. In this approach, we simplify the flow cytometry data by first binning each parameter’s data into discrete bins and select the bins of highest density to be local ‘modes’ or ‘modal bins’ (36).

After first establishing the optimum number of bins for d-dimensional data, ***ν*** (as described in Appendix B), we create a ***d*** *x **ν*** histogram of ***d***-dimensional bins with ***ν*** bins in each parameter. We then assign each observation to the bin that corresponds to the intensities measured in each of the ***d*** parameters. Each bin will specify ***d*** co-ordinates, one for each of the ***d*** parameters.

We select the bins that contain most observations and designate these as ‘modal bins’, such that no modal bin has a ‘neighbouring’ bin also designated as a modal bin. We assign each non-empty histogram bin to its nearest modal bin and thereby create clusters around each modal bin. To execute this, we use an extension of the SOPHE Mode and Cluster Tracking algorithm described in Algorithm 13.1 of Koch (37) and shown in Appendix C.

We build clusters from the local modal bins outwards, by associating each non-empty bin, and the observations contained within, with the closest local modal bin to form clusters. In this way, the number of clusters appropriate to the data is a natural output. The method is fully reproducible as observations are assigned to the same histogram bin each time.

The proportion of empty bins grows as ***d*** increases, and we illustrate this expansion using the clustering of an HIV dataset in Table 1. The proportion of non-empty bins is listed for a range of ***d*** and ***ν***, where ***ν*** is the number of bins by parameter. Note that the proportion of non-empty bins decreases dramatically from 1 (i.e. all bins are non-empty bins) as ***ν*** increases from 2 to 10.

**Table 1.**
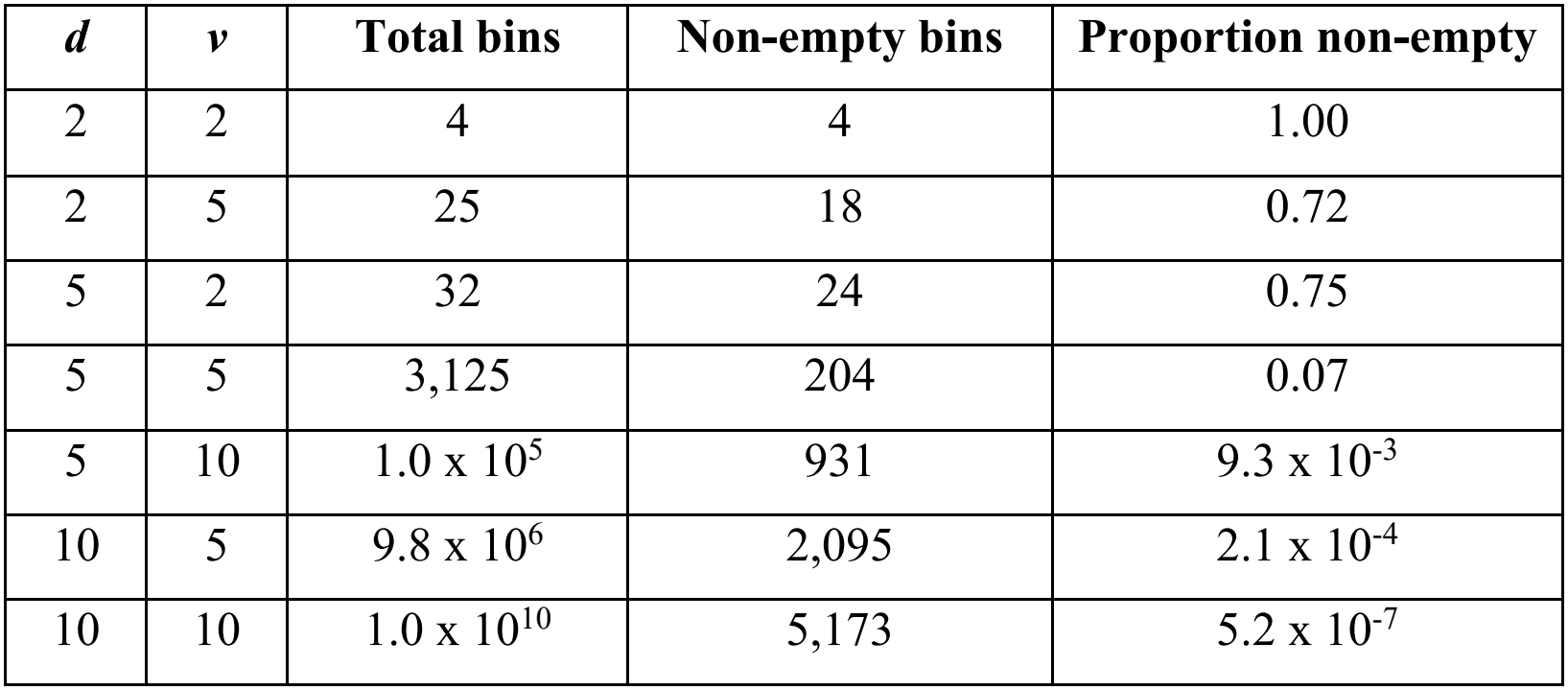
Distribution of data into non-empty and empty bins for increasing numbers of bins per parameter.

### Comparing clusters

We call our methods of comparison for multiple cluster patterns created by SOPHE, ‘Multi-SOPHE’. We simultaneously consider two ‘cohorts’ or groups that are being compared, e.g. those testing seronegative and seropositive for HIV infection, or seronegative and seropositive for CMV infection (see Results section).

We can either compare the data from one sample in each of 2 cohorts, or concatenate the data from a number of individual samples from each cohort, to form 2 respective cohort data files.

### Selecting parameters

By identifying the parameter combinations that create the largest difference between the clusters (or cell subpopulations) of our two cohorts, in this case CMV NEG and CMV POS, we create a ‘signpost’ to the parameter combinations that reveal interesting cell subpopulations that differ between the cohorts. This information can then be used by an expert flow cytometry analyst to perform a traditional gold standard manual gating analysis.

In Table 2 we list the number of potential subpopulation “locations” (defined by expression or not for each parameter), as we vary the parameter subset size, ***q***, from 2 to 12 out of the remaining total of 13 parameters, after the initial gating of non-Treg memory CD4 T cells. An example of a potential CD4 subpopulation location for CMV infection data for a parameter subset size of 3 (out of 13 parameters) is ‘CXCR3+/CD62L-/CCR5+’, and this location contains those cells that express both CXCR3 and CCR5, but do not express CD62L.

**Table 2.** Possible subset locations in 12 parameter data, as the size of the parameter subset size varies.

| ***q***<br>**(subset of 13 parameters for combination)** | **Number of possible parameter combinations** | **Number of possible subpopulations for each combination** | **Combinations x Subpopulations** | **Number of possible subpopulations (x 2)** |
|---|---|---|---|---|
| 2 | 78 | 4 | 312 | 624 |
| 3 | 286 | 8 | 2,288 | 4,576 |
| 4 | 715 | 16 | 11,440 | 22,880 |
| 5 | 1,287 | 32 | 41,184 | 82,368 |
| 6 | 1,716 | 64 | 109,824 | 219,648 |
| 7 | 1,716 | 128 | 219,648 | 439,296 |
| 8 | 1,287 | 256 | 329,472 | 658,944 |
| 9 | 715 | 512 | 366,080 | 732,160 |
| 10 | 286 | 1024 | 292,864 | 585,728 |
| 11 | 78 | 2048 | 159,744 | 319,488 |
| 12 | 13 | 4096 | 53,248 | 106,496 |

For each ***q***, we list the number of parameter combinations, ‘Combinations’, the number of possible subpopulation locations, ‘Subpopulations’, and the resulting number of possible subpopulation locations for the relevant parameter combinations, ‘Comb x Subpop’. In contrast, in a thorough manual gating exercise, each subpopulation location would need to be examined twice, once for each cohort dataset.

For example, to examine all potential subpopulation locations when selecting a subset of 8 from 13 parameters, we must manually gate to a maximum 329,472 subpopulation locations in one cohort, and double that for two cohorts. Not examining all subpopulation locations carries the risk of missing a subpopulation that was discarded by an earlier gating step. By selecting a list of the 8 ‘best’ or most discriminating parameters, we provide a ‘signpost’ to the more interesting parameter combinations. In this example, we reduce the manual gating ‘burden’ to a maximum 256 subpopulation locations per cohort.

### Parameter selection algorithm

We use an exhaustive search through parameter combinations, to identify the parameter combination(s) that differentiate most between cohorts. This is similar to the approach used in Best Subset Selection for regression parameters, detailed elsewhere (38). We create cluster patterns with each parameter combination and rank these according to the selected measure to differentiate the cohorts. The Multi-SOPHE Parameter Selection Algorithm used is given in Appendix D.

### CMV Study participants

Peripheral blood samples were obtained from healthy adults (n = 13) recruited at St Vincent’s Hospital, Sydney with written informed consent (approved by the institutional Human Research Ethics Committee: HREC/10/SVH/130). Healthy adults were categorized as either infected with CMV (CMV POS) or uninfected (CMV NEG), by standard diagnostic CMV serological tests (2).

### 18-colour flow cytometry

PBMC were isolated as previously described (2). A 50 µl aliquot of cells was stained for memory T cell subsets using an 18-colour monoclonal antibody panel (Table S2b), on a 5-laser Fortessa flow cytometer (BD Biosciences) as previously described (2). In particular, staining for CXCR3 was performed using a highly optimized 2-step procedure using CXCR3-Biotin (Miltenyi Biotec Australia), followed by a second step Anti-Biotin-VioBright 515 (Miltenyi Biotec) as previously described (39). The antibodies used in this study are listed in Table S1(a).

This 18 colour panel was optimized to provide clear positive and negative populations of important T cell subsets in PBMC (2), in order to allow clear-cut clustered populations.

### Flow data analysis

Flow cytometry data from each individual was initially gated using FlowJo v10.8.2 on all non-naïve non-Treg CD3+ CD4+ T lymphocytes, as shown in Figure S1 (i.e. excluding first CD45RA+ CD62L+ CD3+ CD4+ naïve T cells, and then CD25high CD127dim Tregs), so that the subsequently analysed cells included all central memory (CD45RA-CD62L+), effector memory (CD45RA-CD62L-) and terminally differentiated memory (CD45RA+CD62L-) subsets (2).

The gated CD4 T cell subset data from all the CMV POS subjects was concatenated in FlowJo to maximize the numbers of cells in the SOPHE clustering (36) step. Similarly, the gated CD4 T cell subset data from all the CMV NEG individuals was concatenated into the CMV NEG file for initial clustering. The resulting respective concatenated FCS files were then jointly clustered and used in the Multi-SOPHE analysis of CMV POS versus CMV NEG, as described above.

### Use of Multi-SOPHE results for further analysis of CMV infection data

Multi-SOPHE interrogated combinations of memory T cell markers that, unsupervised, compared combinations of up to 8 out of 13 markers to identify the combinations that best described the difference in non-naïve non-Treg memory CD4 T cells between CMV POS and CMV NEG healthy adults, as described above and in the Results section.

Eight markers derived from Multi-SOPHE analysis, namely CD49d, Integrin ß7, CXCR3, CCR6, CCR5, CXCR5, CD62L and CD161 were then combined to investigate within subsets of non-naïve non-Treg memory CD4 T cells, by inspection of 4 levels of bivariate manual gating, using FlowJo (v10.8.2, BD Biosciences, San Jose, CA), as previously described (2).

### Use of manual gating for further analysis of CMV infection data

For each individual CMV POS subject studied, the non-naïve non-Treg CD4 T cells were first gated on the non-gut homing (CD49d+Integrinß-) subset, because we had previously observed them to be increased in T cells from a small number of CMV-infected individuals using this 18-colour panel (2). Then the non-gut homing CD4 T cells were gated as 4 subsets defined by bi-variate CXCR3 vs CCR6 staining, then further subdivided by CCR5 vs CXCR5 and then finally further subdivided by CD62L vs CD161 (Figure S1). The same gates were also used for the same subsets for each of the CMV NEG individuals. Gates for positive cells were set using naïve cells that do not express the memory cell markers (2).

Altogether, the proportion of non-naïve / non-Treg / CD49d+ / Integrin ß7 neg / CXCR3+ / CCR6 neg / CCR5+ / CXCR5 neg / CD62L neg cells was calculated as a percentage of CD4 T cells (or also as percentage of non-naïve CD4 T cells) using FlowJo, for the statistical comparison of CMV POS vs CMV NEG individuals, respectively.

### OX40 activation-induced marker (AIM) assay of CMV-specific CD4 T cells

PBMC were assayed for CMV-specific CD4 T cell recall responses in vitro using the OX40 AIM assay as previously described (40). Antigen-specific CD4 T cells were identified in this assay as CD25+CD134(OX40)+ as previously described (40) and then further phenotyped using additional antibodies from the 18-colour staining panel, as listed in Table S1(b).

### Intracellular staining of CD4 T cells

Intracellular staining for the cytotoxic granule markers TIA-1 and Granzyme B, and the transcription factors T-bet and TCF-1, was done (following extracellular staining using selected monoclonal antibodies, from the 18-colour panel as well as the differentiation marker KLRG-1) using the Transcription Buffer Set from BD Biosciences, according to the manufacturer’s directions, as previously described (2). The monoclonal antibodies used are listed in Table S1(c). Gates for transcription factors and cytotoxic markers were set by reference to naïve CD4 T cells in the same samples.

### Non-parametric test of CMV POS and CMV NEG grouped data

Unpaired Mann-Whitney tests were performed to compare differences in the proportions of identified subsets within non-Treg memory CD4 T cells, between individuals from CMV POS and CMV NEG groups, using PRISM (v9.0., GraphPad, Boston, MA).

## RESULTS

We first show that our method correctly identifies well-known relative changes in CD4 and CD8 T cells in blood samples from HIV seropositive and HIV seronegative individuals, respectively.

We then apply the same method to the more complex changes in CD4 T cell subsets in blood, associated with CMV infection in healthy adults. We use Multi-SOPHE to identify the best subsets of the parameters (i.e. the subset of parameters that differentiate most between CMV NEG and CMV POS) and use these to perform a manual gating analysis.

### Multi-SOPHE analysis of HIV infection data

We examine our data in two patient subgroups that are being compared, e.g. in this example, one patient testing seronegative and one seropositive for HIV. We illustrate the application of Multi-SOPHE to HIV NEG and HIV POS datafiles in Table 3, which details the number of observations and parameters, then the number of bins per parameter used in the SOPHE clustering, and how many non-empty bins and clusters are found in this analysis.

**Table 3.**
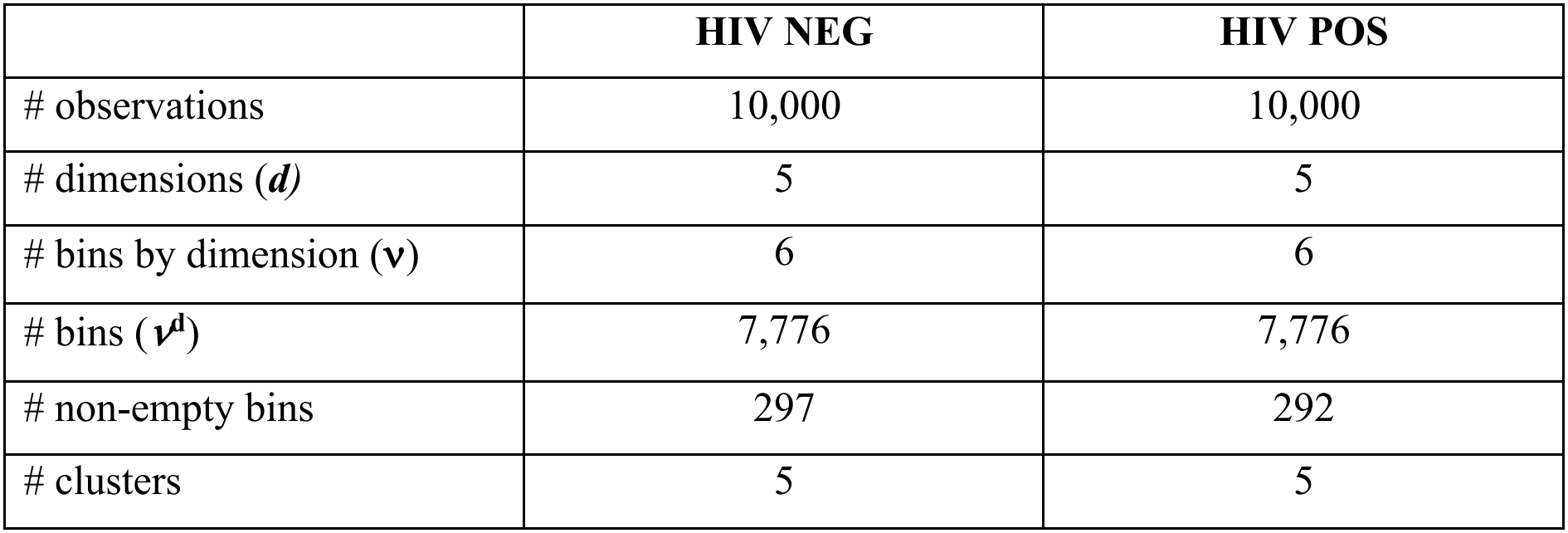
Comparison of the SOPHE clustering results for HIV NEG and HIV POS samples.

|  | **HIV NEG** | **HIV POS** |
|---|---|---|
| # observations | 10,000 | 10,000 |
| # dimensions (***d**)* | 5 | 5 |
| # bins by dimension (**ν**) | 6 | 6 |
| # bins (***ν*<sup>d</sup>**) | 7,776 | 7,776 |
| # non-empty bins | 297 | 292 |
| # clusters | 5 | 5 |

Table 4 then lists the modal bins of the 5 clusters in each patient cohort, respectively, in order from largest to smallest. It includes the number of cells or observations, ‘Obs’, contained in each cluster, and the bin coordinates of the modal bin of each cluster. For example, the modal bin of the largest Cluster 1 in the HIV NEG cohort contains 3,907 cells and its modal bin is at bin 2 in FS (forward scatter), bin 2 in SS (side scatter), bin 5 in CD3, bin 5 in CD4 and bin 3 in CD8.

**Table 4.** Differences in cluster pattern, by bin number along each parameter, for 2 individuals, with and without HIV infection.

|  | **HIV NEG** |  |  |  |  |  | **HIV POS** |  |  |  |  |  |
| **Cluster** | **Obs** | **FS** | **SS** | **CD3** | **CD4** | **CD8** | **Obs** | **FS** | **SS** | **CD3** | **CD4** | **CD8** |
|---|---|---|---|---|---|---|---|---|---|---|---|---|
| 1 | 3907 | 2 | 2 | 5 | **5** | **3** | 2982 | 2 | 2 | 5 | **3** | **5** |
| 2 | 2328 | 2 | 2 | 5 | **3** | **5** | 2400 | 2 | 2 | 5 | **5** | **3** |
| 3 | 1697 | 3 | 4 | 5 | 5 | 4 | 1870 | 3 | 4 | 4 | 4 | 4 |
| 4 | 1666 | 2 | 2 | 4 | 3 | 3 | 1785 | 2 | 2 | 4 | 3 | 3 |
| 5 | 401 | 6 | 5 | 5 | 5 | 4 | 307 | 6 | 4 | 5 | 5 | 4 |

Table 4 shows that the differences in Cluster #1 between the two cohort modal bins appear in the CD4 and CD8 parameters. In the HIV POS sample Cluster #1 now shows the modal bin for the CD8 parameter is now bin 5, ie CD8+ cells, whereas Cluster #1 for HIV NEG shows the modal bin for CD4 was bin 5 ie CD4+ cells. This illustrates the fact that a subject’s number of CD4 T cells in blood will decrease, and CD8 T cells increase, following infection with HIV, leading to the classic inversion of the proportions of CD4 and CD8 T cells (31), resulting in an inversion of these two clusters, corresponding to the change in the most populous T cell subsets in PBMC.

Distances between clusters correspond to distances between cell subpopulations. We have laid out the Euclidean distances between clusters in the HIV POS and HIV NEG cohorts in the heatmap in Figure 1. Cluster labels are indicated by HIV NEG 1 to HIV NEG 5 along the left-hand side, and HIV POS 1 to HIV POS 5 along the top. Darker grid colours represent smaller distances, and lighter grid colours represent larger distances, between modal bins of the respective clusters.

**Figure 1.**
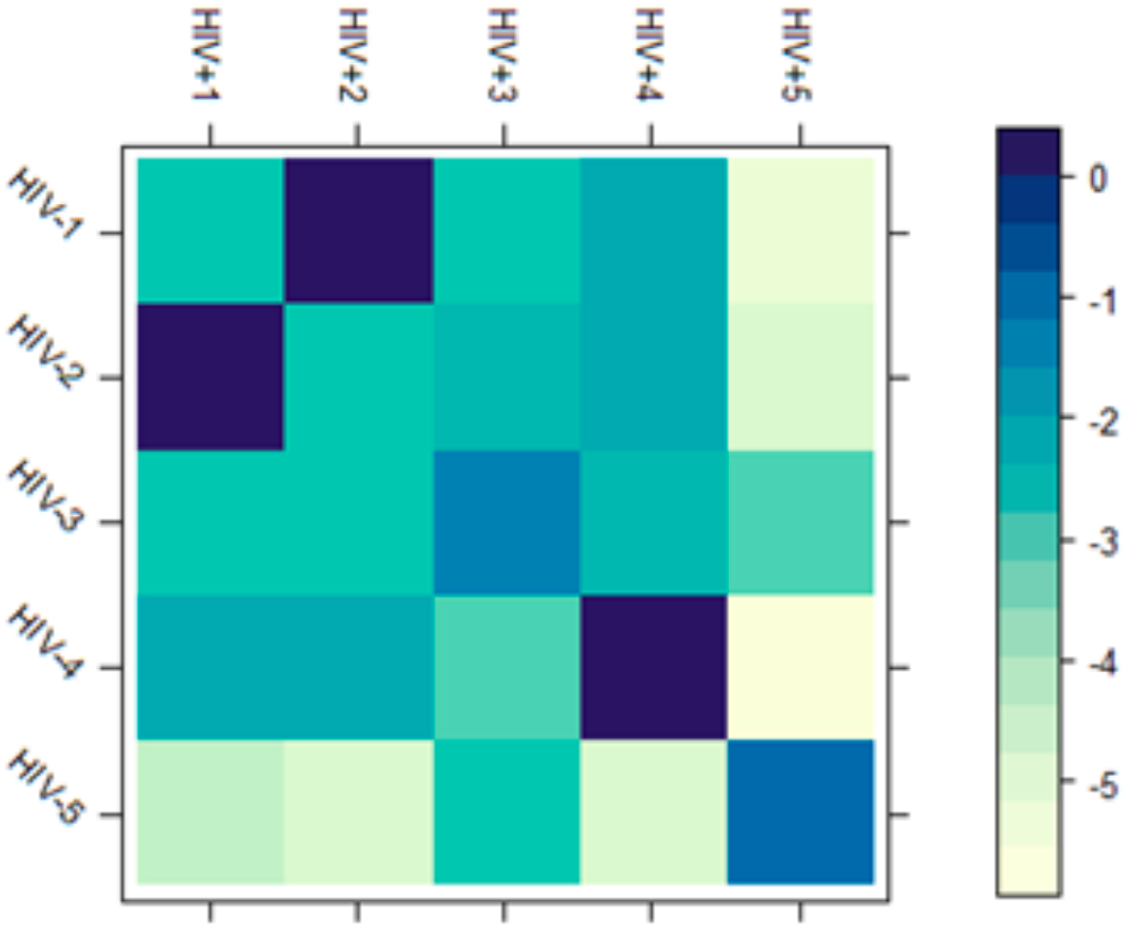
Multi-SOPHE analysis of HIV POS versus HIV NEG Relative Euclidean distances between clusters in the 5 clusters from HIV POS, x axis. and 5 clusters from HIV NEG cohorts, y axis. Darker colour indicates closeness of respective clusters, namely (i) cluster 2 from HIV POS with cluster 1 from HIV NEG; (ii) cluster 1 from HIV POS and cluster 2 from HIV NEG; and (iii) cluster 4 from both HIV POS and HIV NEG.

The increase in CD8 proportions and decrease in CD4 proportions are obvious here also: the distance between cluster 1 in HIV POS and cluster 2 in HIV NEG is 0, and similarly for cluster 2 in HIV POS and cluster 1 in HIV NEG the distance is 0, i.e. the two largest clusters have swapped positions. The distances between HIV NEG5 and HIV POS1 to HIV POS4 are large, but that between HIV NEG5 and HIV POS 5 is smaller: both of these cluster modes have an ‘FS’ modal bin of 6, rather than a modal bin of 2 or 3 in all other parameters, and are considered to be ‘closer’.

### Multi-SOPHE analysis of CMV infection

Using 20 colour flow cytometry (2) we had previously observed an apparent skewing, in a small number of CMV-infected healthy adults, towards non-gut, non-skin homing (CD49d+Beta7-CCR4-) cells within CCR5+ memory CD4 T cells (2). We extended this T lymphocyte subset analysis to PBMC from 13 healthy adults, 8 with chronic CMV infection (CMV POS) and 5 without CMV infection (CMV NEG). In the current study, Multi-SOPHE analysis was applied to flow cytometry data generated using our robust 18-colour panel to delineate important functional subsets of memory CD4 (2). First, for each participant, non-naïve non-Treg CD4 T cells were gated manually using FlowJo and exported as a separate FCS file. Then all CMV POS individual files were concatenated into one file, while all the CMV NEG individual files were similarly concatenated into another file.

We then applied the Multi-SOPHE approach to the concatenated CD4 T cell data jointly for the separate CMV NEG and CMV POS files. In Table 5, we show the Multi-SOPHE output for ***k*** = 2,..,8 for each of the parameters, for example, if we examine the row for ‘ k = 2’ in the tables, the first parameter, CXCR3, occurs 6 times in the top 20 and once in the bottom 20 while the tenth parameter, CD38, does not occur in the top 20 and occurs 6 times in the bottom 20 variable combinations.

**Table 5.** Best and lowest performing combinations of parameters for CMV POS vs CMV NEG CD4 T cells in Multi-SOPHE.

| k | Occurrence of each parameter in BEST 20 combinations |  |  |  |  |  |  |  |  |  |  |  |  |
| no. | CXCR3 | CCR6 | CD49d | BETA7 | CCR5 | CXCR5 | CD62L | CD161 | CD28 | CD27 | CD38 | CD127 | CD25 |
|---|---|---|---|---|---|---|---|---|---|---|---|---|---|
| 2 | **6** | 3 | **5** | 3 | 4 | 1 | **5** | 4 | 4 | 1 | 0 | 2 | 2 |
| 3 | **12** | **8** | 5 | 7 | 2 | 6 | **14** | 1 | 2 | 1 | 1 | 0 | 1 |
| 4 | **14** | **11** | 6 | **11** | 4 | 9 | **17** | 0 | 0 | 3 | 1 | 1 | 3 |
| 5 | **16** | **18** | 9 | **14** | 9 | **13** | **13** | 0 | 7 | 0 | 0 | 0 | 1 |
| 6 | **18** | **20** | **10** | **19** | 8 | **12** | **14** | 2 | 7 | 7 | 0 | 3 | 0 |
| 7 | **20** | **20** | **16** | **19** | **12** | **14** | **14** | 1 | 10 | 4 | 3 | 4 | 3 |
| 8 | **20** | **20** | **19** | **19** | **14** | **17** | **15** | 3 | **11** | 6 | 3 | 6 | 7 |
| k | Occurrence of each parameter in LOWEST 20 combinations |  |  |  |  |  |  |  |  |  |  |  |  |
| No. | CXCR3 | CCR6 | CD49d | BETA7 | CCR5 | CXCR5 | CD62L | CD161 | CD28 | CD27 | CD38 | CD127 | CD25 |
| 2 | 1 | **6** | 2 | **6** | 1 | 3 | 0 | 3 | 1 | 0 | **6** | 5 | **6** |
| 3 | 0 | 6 | 0 | **9** | 4 | 5 | 2 | 2 | **8** | 6 | 5 | 6 | **7** |
| 4 | 0 | 7 | 3 | **9** | 4 | 6 | 0 | 2 | **9** | 4 | **16** | **11** | **9** |
| 5 | 3 | 4 | 1 | 10 | 9 | 10 | 5 | 6 | **18** | **13** | **16** | **14** | **11** |
| 6 | 1 | 2 | 3 | **10** | 9 | 8 | 3 | 8 | **16** | **14** | **19** | **16** | **11** |
| 7 | 0 | 2 | 7 | 9 | **12** | 9 | 4 | **12** | **17** | **15** | **20** | **18** | **15** |
| 8 | 1 | 1 | 8 | **11** | **14** | 10 | 9 | **14** | **19** | **18** | **20** | **17** | **18** |

Table 5 clearly shows that the combinations of parameters that contribute most to large differences between the positive and negative are complementary to those combinations that contribute least to the difference: For the best performers, a pattern or parameters emerges starting with 4 parameters, and in each case CXCR3, CD62L, CCR6, and BETA7 contribute as part of the best combinations. As k grows, CXCR5, CD49d are added. In contrast the combinations of parameters contributing least to the difference, and starting again at k=4, are CD28, CD38, CD127 and CD25.

We then finally ranked the CD4 T Cell analysis parameters according to their frequency in the top 20 parameter combinations *less* their frequency in the bottom 20 parameter combinations, which we call ***q*_TB,_** in Table 6. This showed that the top 6 individual parameters were CXCR3, CCR6, CD62L, CD49d, integrin ß7 and CXCR5.

**Table 6.** Final ranking of parameters.

| **Rank** | **Parameter** | ***q*** **<sub>TB</sub>** **<sup>1</sup>** |
|---|---|---|
| 1 | CXCR3 | 100 |
| 2 | CCR6 | 72 |
| 3 | CD62L | 69 |
| 4 | CD49d | 46 |
| 5 | BETA7 | 28 |
| 6 | CXCR5 | 21 |
| 7 | CCR5 | 0 |
| 8 | CD161 | -36 |
| 9 | CD28 | -47 |
| 10 | CD27 | -48 |
| 11 | CD25 | -60 |
| 12 | CD127 | -71 |
| 13 | CD38 | -94 |

<sup>1</sup> ***q*** **<sub>TB</sub>** equals frequency in the top 20 parameter combinations less their frequency in the bottom 20 parameter combinations

It should be stressed however that it was their consistent roles in the systematic combinations that led to the rankings, not necessarily as single parameters, per se.

### Manual gating using 8 selected parameters

Importantly, our previous experience with these T cell differentiation/trafficking markers had showed that sequential combinations of CCR5 vs CXCR5, then CD49d vs integrin ß7, then CXCR3 vs CCR6, and then CD62L vs CD161, revealed important heterogeneity of memory CD4 T cells (2). Therefore, the parameters CCR5 and CD161 were added to the top 6 parameters identified by Multi-SOPHE to perform the manual gating of the concatenated non-naïve, non-Treg, non-gut homing memory CD4 T cells based on the top ranked parameters from Table 6. Manual gating using sequential bivariate plots of CD49d vs integrin ß7 (3 subpopulations), CXCR3 vs CCR6 (4 subpopulations), CXCR5 vs CCR5 (3 subpopulations), and CD62L vs CD161 (4 subpopulations) is shown for the concatenated data for CMV POS versus CMV NEG, respectively, in figure 2A. There was an expansion of the non-gut homing CD49+ / Integrin ß7- / CXCR3+ / CCR6- / CCR5+/ CXCR5- / CD62L- (CD161+ and CD161-) subset of non-naïve, non-Treg memory CD4 T cells seen in the CMV POS data (Fig 2A, upper far right) compared to CMV NEG data (Fig 2A, lower far right).

**Figure 2.**
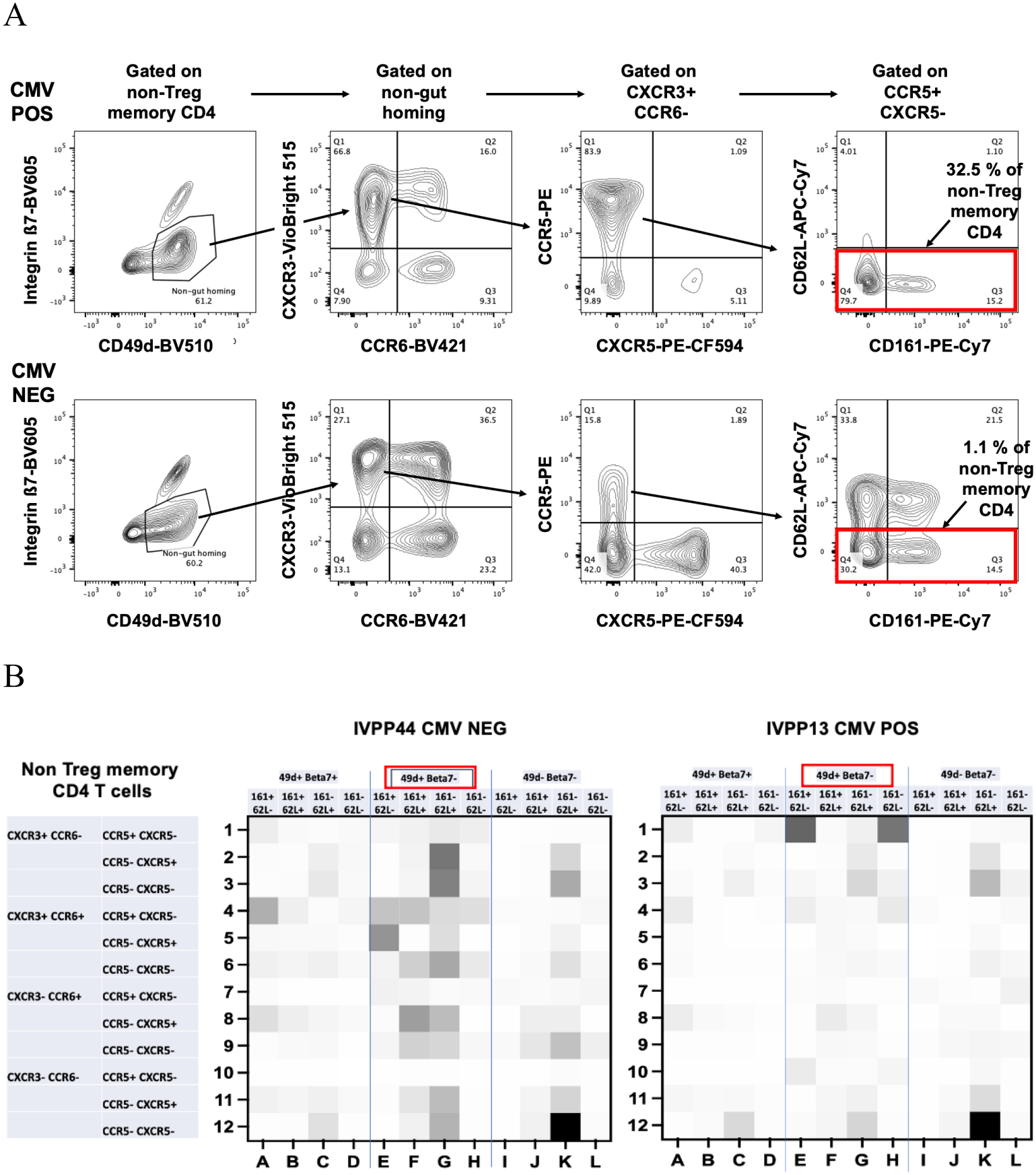
Manual gating analysis of CMV POS versus CMV NEG A – Sequential bivariate manual gating using the parameters identified by the Multi-SOPHE statistical approach. Upper flowplots are from the concatenated CMV POS file and lower flowplots are from the concatenated CMV NEG file. The indicated regions in the far right flowplots show the great expansion of non-gut homing CXCR3+ CCR6- CCR5+ CXCR5- CD62L- cells as a proportion of non-Treg memory CD4 T cells in the CMV POS file. B - Heatmap showing the relative number of cells within non-naïve non-Treg CD4+ T cells, highlighting non-gut, non-skin homing (CD49d+Integrin ß7-) with sequential bivariate manual quadrant gates for CXCR3/CCR6, CCR5/CXCR5 and CD161/CD62L, showing differences in relative cell numbers (darker squares represent a larger number of cells) between a representative CMV NEG individual (left) and a representative CMV POS individual CD4 data. (right).

The results for 2 representative individuals are shown as heatmaps in Figure 2B, confirming at the individual level that, across 144 possible sub-populations, there was an expansion of the same non-gut homing CD49+ / Integrin ß7- / CD62L- (CD161+ and CD161-) / CXCR3+ / CCR6- / CCR5+/ CXCR5- subset of non-naïve, non-Treg memory CD4 T cells in the example CMV POS data (Fig 2B, right) compared to CMV NEG data (Fig 2B, left).

Furthermore, Figure 3A illustrates the relative difference in proportions of cells in each grid location for the CMV POS individual versus the CMV NEG individual (grid locations 1-12 and A-K as from Figure 2B), displayed as a new heatmap, calculated as ratios for each grid location. Blue indicates a higher proportion of cells in that grid location in the CMV POS sample, and red indicates a higher proportion of cells in that grid location in the CMV NEG sample. The CMV POS sample has much more dense cell subpopulations in the grid locations E1 and H1 of the middle panels which contain the CD49d+ / Integrin Beta7- subpopulations. Conversely, CMV NEG has more dense subpopulations at grid locations E5, G2 and G6.

**Figure 3.**
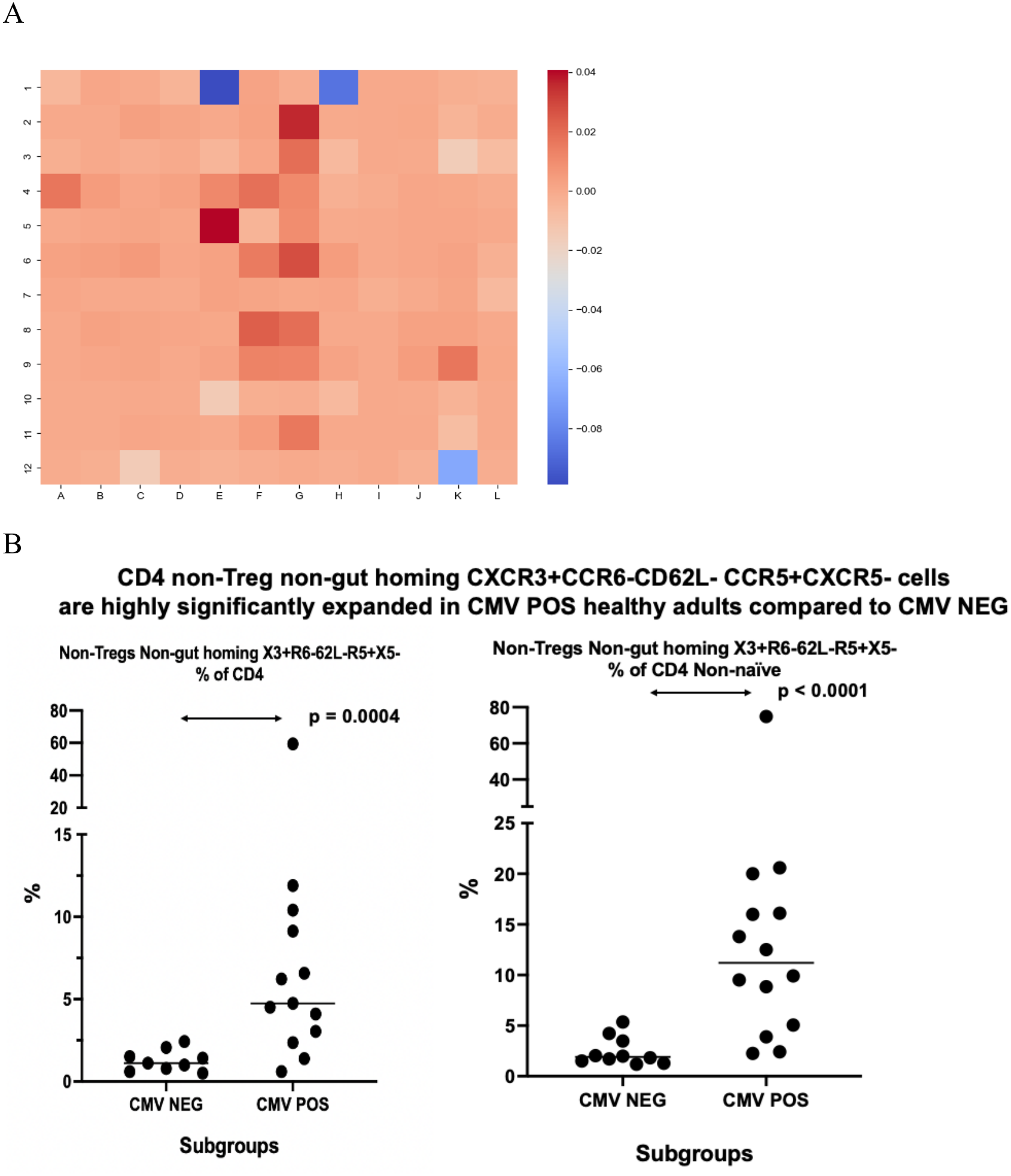
Differences in subsets of CD4 T cells for CMV POS and CMV NEG individuals A - Ratios derived from the two individual heatmaps from Figure 2B. Relatively higher subpopulations in the CMV POS individual, compared to the CMV NEG individual, are shown in blue. Conversely, red squares show relatively lower subpopulations in the CMV POS individual, compared to the CMV NEG individual. B - Manually gated non-naïve, non-Treg non-gut, non-skin homing (CD49d+Integrin ß7-) CD62L-CXCR3+ CCR6- CCR5+ CXCR5- cells as a percentage of CD4 T cells for CMV NEG vs CMV POS individuals (left) or as a percentage of non-naïve CD4 T cells (right).

In Figure 3B, when we looked at data from all individuals separately, there was a significant difference in the proportion of the non-Treg, non-gut homing CD49d+ Integrin ß7- CXCR3+ CCR6- CD62L- CCR5+ CXCR5- cells, as a percent of CD4 T cells, between CMV POS vs CMV NEG individuals (Figure 3B, left), or more specifically as a highly significant difference between the proportions as percent of memory CD4 T cells (median (IQR): 11.2% (4.8-17.1) vs 1.9% (1.4-3.7), respectively; p<0.0001 by Mann Whitney test; Figure 3B, right).

### CMV antigen-specific non-gut homing CD62L- CXCR3+ CCR6- CCR5+ CXCR5- CD4 T cells

Importantly, we confirmed, using the 2-day OX40 AIM assay (40), that CMV-specific recall memory CD4 T cells were predominantly non-gut homing CD62L- CXCR3+ CCR6- CCR5+ CXCR5- (Figure 4). Therefore, these CMV antigen-specific cells clearly represent an antigen-driven expansion of the CD49d+ Integrin ß7- CD62L- CXCR3+ CCR6- CCR5+ CXCR5- subset of memory CD4 T cells.

**Figure 4.**
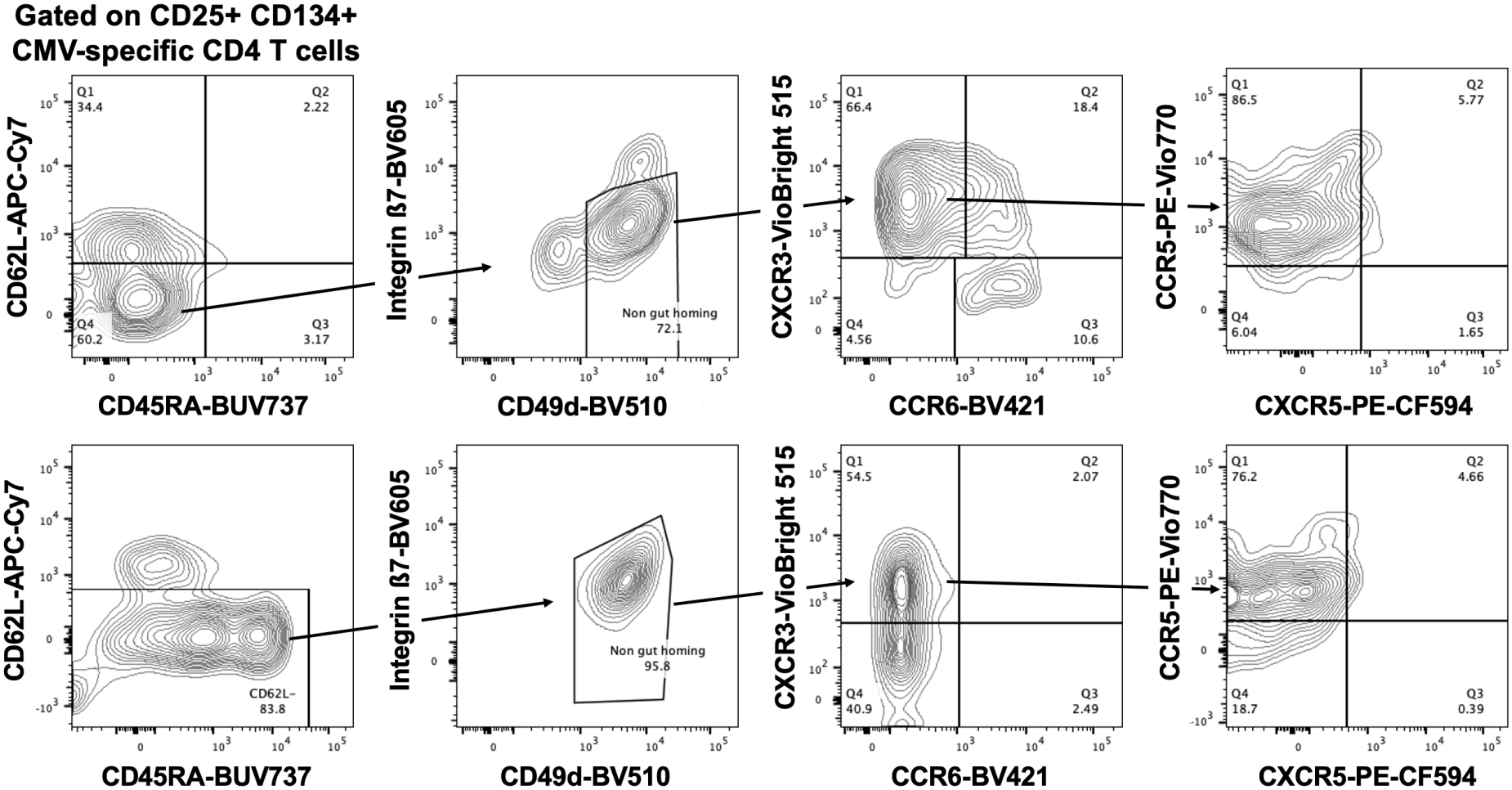
CMV antigen-specific memory CD4 T cells in CMV POS individuals Representative flow plots from two CMV POS individuals showing that manually gated CD25+CD134+ CMV-specific CD4 T cells, from the OX40 AIM assay, are skewed to non-gut homing (CD49d+ Integrin ß7-) CXCR3+ CCR6- CCR5+ CXCR5- cells

We further analysed the expanded non-gut homing CXCR3+ CCR6- CD62L- CCR5+ CXCR5- CD4 T cells in CMV POS PBMC and found that they were predominantly cytotoxic T lymphocytes (CTL), containing cytotoxic granules, stained with the TIA-1 antibody (that recognizes the protein product of the *NKG7* gene (41)), and the cytotoxic effector molecule Granzyme B (Figure 5A, left). These markers were also shown for CD8 T cells as expected, as a reference, in the same samples (Figure 5A, right).

**Figure 5.**
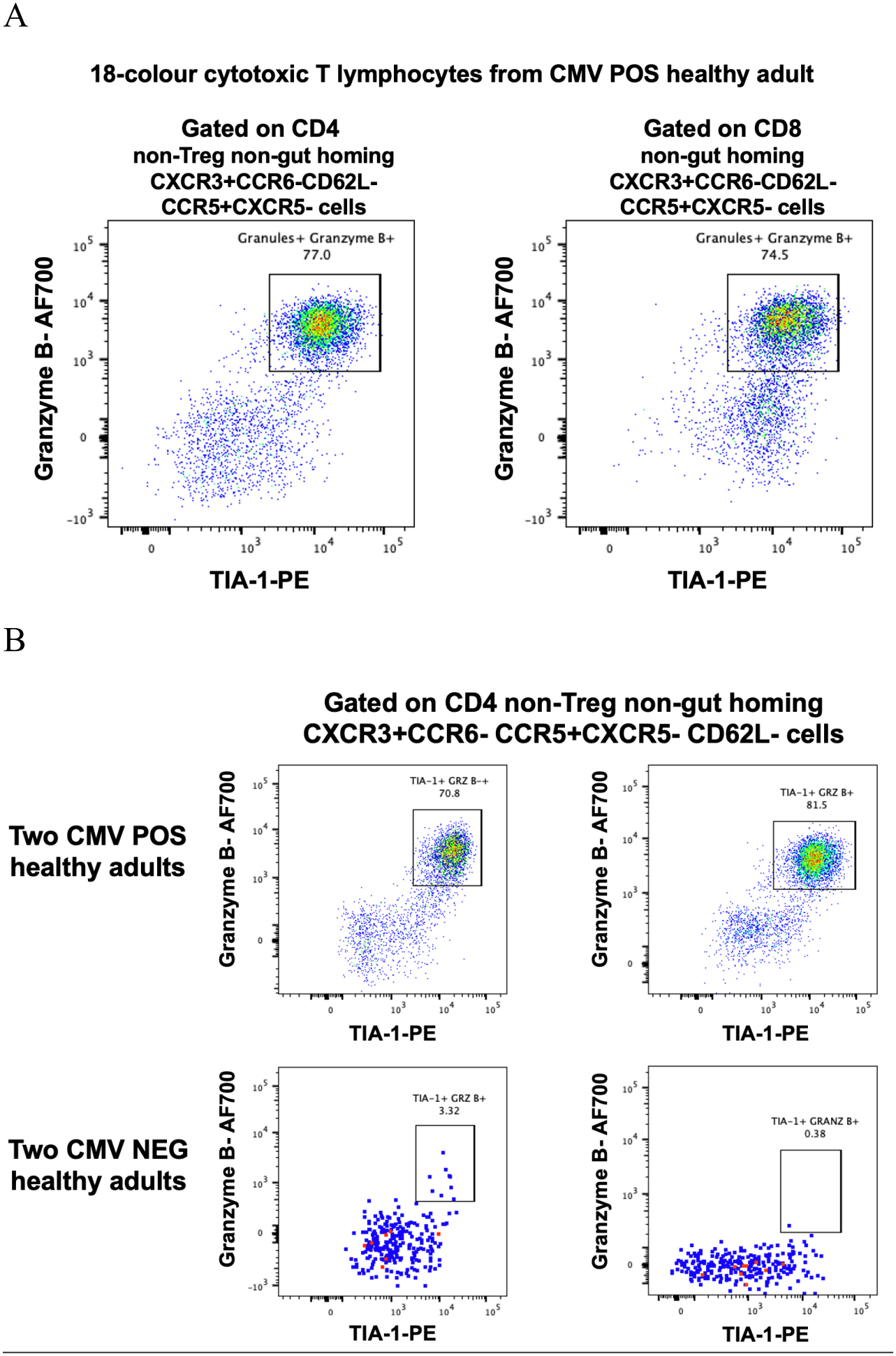
Expanded subset of CD4 T cells from CMV POS are cytotoxic T lymphocytes A – In a representative CMV POS individual, manually gated non-naïve non-Treg non-gut homing CD49d+Integrin ß7-) CD62L-CXCR3+ CCR6- CCR5+ CXCR5- CD4 T cells (left) are predominantly Granzyme B+ and contain cytotoxic granules (TIA-1+), identifying them as cytotoxic T lymphocytes (CTL), analogous to known CD8 CTL as a reference (right). B - Representative flow plots from two CMV POS (upper) and from 2 CMV NEG (lower) individuals, showing that the prominent non-naïve, non-Treg non-gut homing (CD49d+ Integrin ß7-) CD62L-CXCR3+ CCR6- CCR5+ CXCR5- Granzyme B+ TIA-1+ CD4 CTL, in CMV POS individuals, are missing in CMV NEG individuals.

There was a stark absence of TIA-1+ Grz B+ CD4 CTL with the CXCR3+ CCR6- CD62L- CCR5+ CXCR5- phenotype in CMV-NEG individuals (Figure 5B).

In further analysis, these Grz B+ CD4 CTL from CMV POS individuals predominantly expressed another marker of CTL, namely KLRG1, and the Th1 transcription factor T-Bet (Figure 6A, upper left), compared to central memory (TCM) CD4 T cells, using gates based on negative expression by naïve CD4 T cells in the same samples.

**Figure 6.**
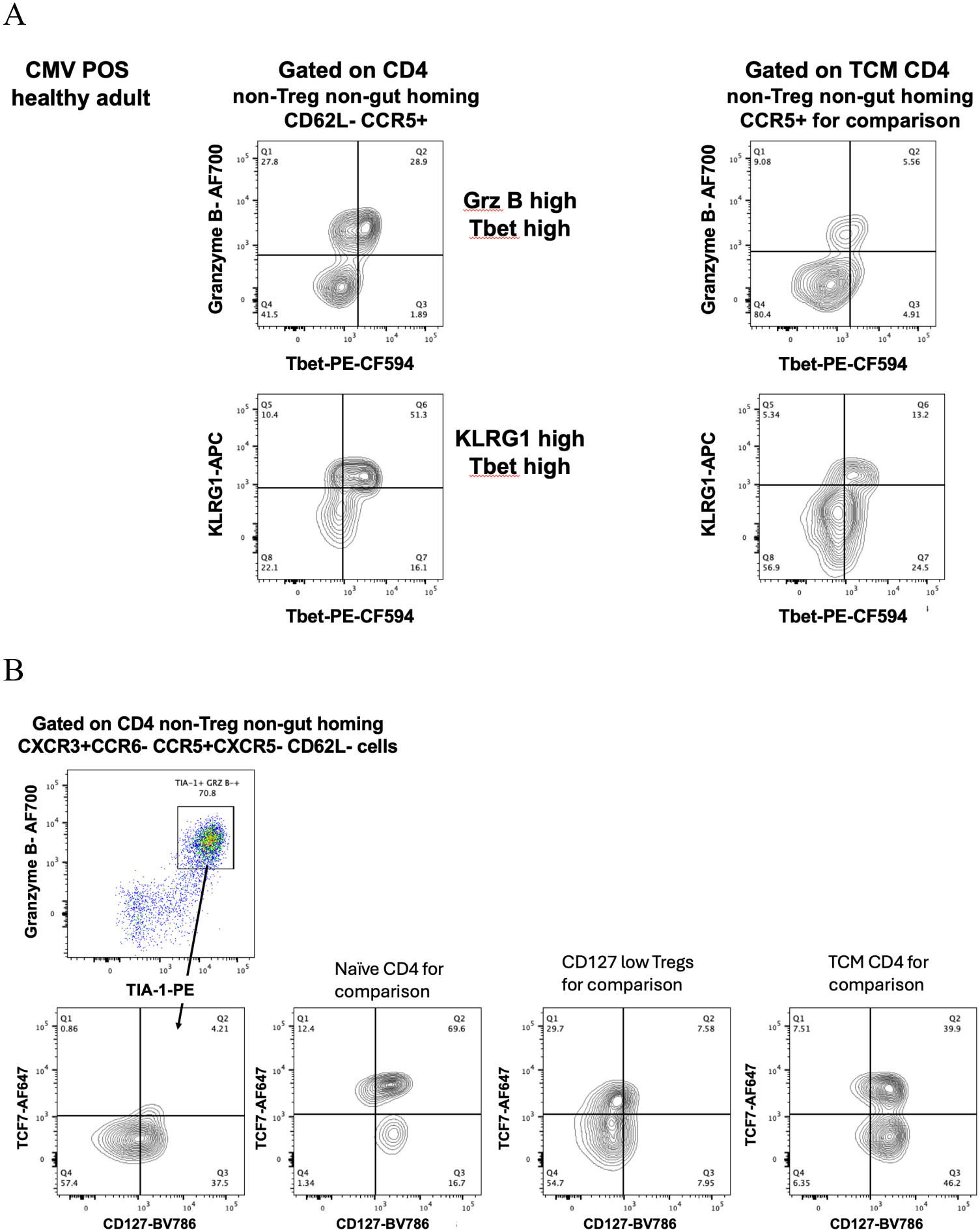
Differentiation state of CD4 CTL in CMV POS A - Representative flowplots showing that non-naïve, non-Treg non-gut, homing (CD49d+ Integrin ß7-) CD62L-CXCR3+ CCR6- CCR5+ CXCR5- Granzyme B+ CD4 CTL are predominantly T-bet high and KLRG1 high. The same flowplots for central memory (Tcm) CD4 T cells are shown for comparison on the right. B - Representative flowplots showing that non-naïve, non-Treg non-gut homing (CD49d+ Integrin ß7-) CD62L-CXCR3+ CCR6- CCR5+ CXCR5- Granzyme B+ CD4 CTL are predominantly TCF-7 low and CD127 low. The same flowplots for naïve CD4, Treg CD4 and central memory (Tcm) CD4 T cells are shown for comparison to the right.

Conversely, the TIA-1+ Grz B+ CD4 CTL from CMV POS individuals had lower expression of the IL-7 receptor (CD127) and were negative for the transcription factor TCF7 (Figure 6B, lower left), compared to TCM CD4 T cells, using gates based on their expression in naïve CD4 T cells. and Treg cells in the same samples.

These results indicate that the CXCR3+ CCR6- CD62L- CCR5+ CXCR5- CD4 CTL, specific for CMV antigen, are highly differentiated, less reliant on IL-7 for homeostasis, similar to Tregs (42), and consistent with having already expanded in vivo, but possibly having limited future proliferation potential, apparently lacking TCF7.

## DISCUSSION

In this study we explore and develop a computationally efficient and non-parametric statistical approach, Multi-SOPHE, to effectively analyse high dimensional flow cytometry data. Unlike previous methods, we ***(i)*** make no distributional assumptions (such as normality or t-distributions), ***(ii)*** can simultaneously and efficiently compare multiple flow cytometry datasets, and ***(iii)*** calculate the appropriate number of clusters or subpopulations for each dataset in a data-driven way. Our methods are independent of any imbalance between the relative sizes or underlying distributions of the cell subpopulations.

Since our original SOPHE clustering method is fully data driven and reproducible (28, 29), it has thus allowed development of jointly clustering two separate files of high parameter flow cytometry data, and then directly comparing the results. With the current increase in the number of parameters that can be captured in flow cytometry, currently as many as 50 (43), there is an obvious imperative for more automated, systematic analysis of differences between different samples. The original report of the SOPHE algorithm showed it was completely suitable for clustering higher parameter T cell flow data, within a single file, and could be utilized as a Java-based GUI showing 3D animations of cluster modes and size, in very short time frames (36). Therefore, the SOPHE algorithm can be a solid basis for the statistical Multi-SOPHE approach to comparing patient subgroup datafiles.

Analysis of very high parameter flow cytometry has proven challenging, and clearly manual gating of all possible bivariate plots has become impossible. However, while unsupervised analysis may be affected by the curse of dimensionality (44), it has to be emphasized that in our own experience, extra dimensions have delivered clarity to important CD4 T cell subpopulations that were previously not able to be reliably visualized. Important examples have included: (i) the use of CD127 to allow Treg identification in bivariate plots with CD25 (42); (ii) use of CD45RO to aid identification of highly activated CD38++ antigen-specific CD4 T cells in acute viral infections (45–47); (iii) the combination of CD45RO, CD49d and integrin ß7 staining to identify gut-homing versus non-gut homing CD4 T cells (48, 49); (iv) reciprocal expression of CCR5 and CXCR5 on circulating human memory CD4 T cells, delineating cellular immunity versus humoral immunity, respectively (36); (v) identification of T follicular helper cells in human lymph nodes as CXCR5+/CD127-/PD-1 high/Bcl-6+ TFH cells, in fine needle biopsies of lymph nodes, demonstrating germinal centre activity (50); and (vi) combining CD25 and CD134 (OX40) co-expression in bivariate plots to identify recall antigen-specific CD4 T cells in vitro (40), in what is now termed an AIM assay.

So there is a clear rationale to increase dimensions to better identify additional relevant subsets of CD4 T cells in blood and tissue. An important application, for example, was defining the heterogeneity of human CCR5+ CD4 T cells, that are the main cellular target of HIV-1 infection, using 18 to 20 colour analysis (2). Previously, the SOPHE algorithm showed that the CCR5+ and CXCR5+ subsets of circulating CD4 T cells were reciprocal subpopulations, not previously observed by manual gating in older 11-colour data (36).

In the current study, the markers revealed by the combination of Multi-SOPHE and manual gating revealed a clear difference between CD4 T cells from CMV POS and CMV NEG, respectively. The phenotype of CD49d+ Integrin ß1- CXCR3+ CCR6- CD62L- CCR5+ CXCR5- CD4 CTL, allowed further analysis showing that this novel subset in CMV POS individuals contained cytotoxic granules plus cytotoxic effector molecules including granzymes and perforin. Additionally, the CXCR3+ CCR6- cell surface phenotype, as well as the intracellular presence of the transcription factor T-bet, are associated with Th1 CD4 T cells, which are known to be important in anti-viral immunity (51).

It is noteworthy, then, that the Multi-SOPHE approach showed that discriminatory power of important markers actually became much clearer as the number of parameters in the combination analysis increased from 2 up to 7 or 8 parameters at once, especially CXCR3 (Table 5) – that combinations increase resolution, in contrast to the curse of dimensionality,

Similarly, Figure 2 shows that the addition of CD49d and integrin ß7 in the panel was critical to identification of the differences in datafiles from CMV POS versus CMV NEG. This combination of CD49d and integrin ß7 is rarely included in published high parameter studies of human T cells in PBMC, yet we previously recognized that the distinction of gut-homing CD49d+ / integrin ß7+ versus non-gut, non-skin-homing CD49d+ / integrin ß7- memory CD4 T cells was very important in studies of circulating HIV-infected CD4 T cells (49).

Many studies have previously reported that chronic CMV infection results in significant perturbations in the subset composition of circulating T lymphocytes (33, 34). One study in particular investigated differences in 204 immune parameters, including 95 cell populations, between monozygotic twins discordant for CMV infection and reported that just over half of the parameters showed differences that were associated with CMV infection (52), but that study only reported very limited description of those differences, simply naming them as effector T cells.

We had previously described the association of increased proportions of CCR5+ CD4 cytotoxic T lymphocytes (CTL) in CMV infected healthy adults compared to CMV uninfected healthy adults (53), following our original report of CD4 CTL prominent in some samples of human blood (54). In those studies, CD4 CTL had been identified using the cytotoxic granule-specific TIA-1 antibody (41), as well as perforin and there was already a clear difference associated with CMV infection (53). Prominent increases in CD4 CTL in CMV infection have now been widely confirmed and even broadened to some other viral infections and vaccinations (55).

Importantly, a recent study has also reported that CD4 CTL, including a large proportion that were CMV- or HIV-specific CD4, were an expanded cellular reservoir for HIV-1 (56), presumably through expression of cell surface CCR5 (53). We have also more recently reported that CXCR3+ / CCR5+ / CD49d+ / integrin ß7- memory CD4 T cells were the predominant phenotype of CD4 T cells found in CSF samples, from HIV-infected individuals – these CSF CD4 T cells were positive for intracellular HIV-1 RNA transcripts and were related to ongoing brain injury (39).

We had previously used 20-colour flow cytometry to map important subsets of CCR5+ memory CD4 T cells (2), since these cells are the principal target of HIV infection (31). We had found an increase in non-Treg non-gut non-skin homing CCR5+ memory CD4 T cells, and at the same time, an increase in CD27-CD28- CD4 CTL, in a small number of CMV POS individuals (2). The current study therefore confirms and extends this previous study. Our results are also corroborated by a combined flow cytometry and RNA-seq study showing a prominent population of CD4 CTL in CMV POS individuals (57). This study used a combination of manual gating and unsupervised clustering using flowSOM plus tSNE visualization, identifying 6 clusters including TEM and CD57+ TEMRA CD4 T cells as increased in CMV POS individuals. Further transcriptomic data confirmed differential expression of many CTL marker genes, mainly in the CD57+ TEMRA cluster, especially *NKG7* (which encodes the cytotoxic granule marker TIA-1) but reported differential expression of *CXCR4* and *CX3CR1* (a well known marker of TEMRA (58)), but missed our clear expression of CXCR3 and CCR5, or integrins CD49d and ß7 on the novel cell subset in our study.

Furthermore, we have used the OX40 AIM assay (40) to confirm that CMV-specific CD4 T cells, were predominantly in the expanded, skewed CXCR3+ CCR5+ population, also consistent with our previous results (2). Several earlier studies of model murine viral infections have shown that CXCR3 is important in the precise localization of antigen-specific CD8 T cells to sites of viral replication (51, 59–62).

Recently, it has also been shown that SARS-CoV-2 spike antigen-specific CD4 and CD8 T cells are predominantly CXCR3+ CCR5+ during breakthrough infection in previously vaccinated individuals (63). Chronic inflammation, such as due to hepatitis, may drive upregulation of CXCR3 on many circulating CD8 T cells, including viral antigen-specific CD8 T cells (64). Therefore, it will be important to further study this subset of memory CD4 and CD8 T cells in other human viral infections.

One limitation of the current study is that we have not directly compared our Multi-SOPHE statistical approach to other algorithms, but the power of our approach in this study has been the combination with expert manual gating, rather than end-to-end automation. Nevertheless, it should be noted that our 18-colour panel has been highly optimized to give the best possible resolution between positive and negative populations for the markers used (2), as shown in Figure S1, which presumably contributes to more reproducible clustering (36).

Indeed, future studies will be needed to help resolve subsets with many markers, with less clearly defined positive and negative CD4 T cells in PBMC, that could be more problematic for automated methods, such as the important checkpoint inhibitor PD-1 (CD279) (65), and similarly for lineage defining transcription factors and cytokines with very low expression on PBMC, such as BLIMP-1 and IL-10 (66). Expansion of flow panels to 30-40+ markers in conjunction with single-cell RNA seq approaches will probably be fruitful, as Multi-SOPHE can select the best subsets of parameters to allow expert inspection.

Overall, Multi-SOPHE provided an essential step in identifying the most relevant markers that identified differences for CD4 T cells from CMV POS versus CMV NEG. This was possible by allowing manual expert inspection of a more manageable number of important discriminatory markers. This supervised plus unsupervised approach to joint clustering will be extremely useful for discovery, as flow cytometry reaches 30-50 parameters, such as in current mass cytometry or spectral fluorescence flow cytometry (1).

## Acknowledgements

The results in this paper forms part of research carried out during PhD research of the first author (LC), and was partially carried out as an APR.Intern (APR is the industry engagement arm of Australian Mathematical Sciences Institute) project at St.Vincent’s Hospital, Sydney. It was partly funded by St.Vincent’s Hospital, Sydney, in conjunction with the APR.Intern and the ‘Women in STEM and Entrepreneurship’ grants program, delivered by APR on behalf of the Department of Industry, Science and Resources.

## AUTHOR CONTRIBUTIONS

Lucy Conran: Conceptualization; investigation; methodology; writing – original draft; reviewing and editing.

Inge Koch, Berwin Turlach and John Zaunders: Conceptualization; methodology; supervision; reviewing and editing.

## DATA AVAILABILITY STATEMENT

The data that support the findings of this study are available from the corresponding author upon reasonable request.

## CODE AVAILABILITY

The MATLAB that generated the Multi-SOPHE results, and the Python code version, is available from the authors.

