## Supplementary data for "A novel subset of human memory CD4 T cells associated with chronic Cytomegalovirus infection revealed by Multi-SOPHE clustering of 18-colour flow cytometry data"

### Supplementary Methods and Data

#### Appendices

**A** Details of the Multi-SOPHE measure used in our analysis

**B** Selecting the optimum $\boldsymbol{\nu}$ for Multi-SOPHE

**C** SOPHE Mode and Cluster Tracking Algorithm

**D** Multi-SOPHE Parameter Selection Algorithm

**E** SOPHE running times in MATLAB v Python

#### ***Appendix A***

##### ***Multi-SOPHE measure used to compare cluster patterns in our analysis***

We have developed a range of measures from which a user may select to calculate the difference between cluster patterns in cohorts (1). The measure we used in the CMV analysis to calculate the distance between cluster patterns in formed in two cohorts, which we call A and B, is one we call $\text{dist}\ell_2$. We first calculate the Euclidean distance, $d_2$, between the bin coordinates of the modal bins of each of each $i^{th}$ cluster, $m_{Ai}$ and $m_{Bi}$, using the $\ell_2$ distance:

$$d_2(m_{A_i}, m_{B_i}) = \|m_{A_i} - m_{B_i}\|_2 = \left( \sum_{j=1}^{d} (|m_{A_i j} - m_{B_i j}|)^2 \right)^{\frac{1}{2}},$$

We then weight $d_2(m_{Ai},m_{Bi})$ for the proportion of observations in each cluster and the number of clusters in each clustering arrangement to calculate $\text{dist}\ell_2$.:

$$dist_{\ell_2} = \sum_{i=1}^{k_{min}} d_2(m_{A_i}, m_{B_i}) prop_A(i) k_A prop_B(i) k_B.$$

If the cluster arrangements have unequal numbers of clusters, i.e. $k_A \neq k_B$, we add an appropriate penalty to $dist_{\ell_2}$ for the additional clusters in the larger clustering arrangement.

#### *Appendix B*

##### *Selecting the optimum number of bins ν for Multi-SOPHE*

We set the number of bins by dimension to a common $\nu$, i.e. we create the same number of histogram bins in each dimension. Each bin is a d-dimensional cuboid.

The approach recommended for selecting an appropriate $\nu$ (Reference (2)) is to start with a small number of bins and repeat the application of SOPHE a number of times, each time incrementing the number of bins by one. Then, select $\nu$ as the number of bins after which the maximum number of clusters reduces for the first time. In doing so, we maximise information within the clustering with the highest number of clusters, but minimise the complexity inherent in additional bins.

In Table A1, we demonstrate with a sample from our CMV data that as $\nu$ increases from 3 to 9, the number of clusters first rises to 5 when $\nu = 7$, then plateaus and reduces thereafter. In this example, the optimum $\nu$ would be 7.

**Table A1**

| $\nu$ | # clusters |
| --- | --- |
| 3 | 2 |
| 4 | 3 |
| 5 | 4 |
| 6 | 4 |
| 7 | 5 |
| 8 | 5 |
| 9 | 4 |

As our approach with Multi-SOPHE is to compare cluster patterns in different data by reference to the cluster modal bins coordinates, it is important that we apply a common number of bins to each set of data under analysis.

We first establish the optimum number of bins for each dataset we compare with Multi-SOPHE as recommended above for SOPHE, and if the datasets have the same optimum number of bins, we select this number as our common $\nu$. If they are not equal for both datasets, we treat $\nu$ as a tuning parameter and select the same $\nu$ that reveals the most variation between the clusters and modal bin coordinates of both datasets (1).

#### *Appendix C*
#### *SOPHE Mode and Cluster Tracking Algorithm*

---

*Mode and Cluster Tracking with SOPHE*

Let $X$ be $d$-dimensional data. Fix an integer threshold $\theta_0 > 0$, and an integer number of bins $\nu > 1$.

**Step 1S** For each variable $j \leq d$ find its range $R_j$ and scale $R_j$ to the interval $[0, 1]$.

**Step 2S** Divide the interval $[0, 1]$ into $\nu$ equal bins each of binwidth $h_\nu = \nu^{-1}$. Let $L_\nu = \nu^d$ be the total number of bins, and let $B_\ell$ (with $\ell \leq L_\nu$) be $d$-dimensional cubes of width $h_\nu$.

**Step 3S** Find non-empty bins: Find the number of observations $n_\ell$ in each bin, and put $\mathcal{B}_{\theta_0} = \{B_\ell \, : \, n_\ell > \theta_0\}$.

**Step 4S** Track modes: For each bin $B_\ell \in \mathcal{B}_\theta$ calculate an estimate $g_0$ of the standard multivariate histogram or an estimate $f$ of the second order polynomial histogram estimator $g_2$. If $f$ achieves a local maximum for some $B_k$, then $B_k$ contains a mode. Let $\mathcal{B}_{\text{modes}}$ be the set of modal bins.

**Step 5S** Determine clusters: For each modal bin $B_k \in \mathcal{B}_{\text{modes}}$ find the neighbouring non-empty bins, starting with the largest modal bin.

**Step 6S** Order clusters: For the clusters $\mathcal{C}_\kappa$ determined in Step 5S, order the clusters by their number of observations, starting with the largest cluster $\mathcal{C}_1$.

**Step 7S** Increase $\nu$ to $\nu + 1$, and repeat Steps 2S–7S for the new number of bins, while the number of modes and clusters increases.

---

*Joint Clustering with Multi-SOPHE*

Let $X_A$ and $X_B$ denote datasets with $d$ variables. Fix an integer threshold $\theta_0 > 0$, an integer number of bins $\nu > 1$ and a distance $\Delta$.

**Step 1M** For each variable $j \leq d$ find the range $R_j$ appropriate for both datasets and scale it to the interval $[0, 1]$.

**Step 2M** For $X_A$ carry out Steps 2S – 6S of Algorithm **??** and let $\nu_A$ be the optimal number of bins. Repeat for $X_B$ and determine its optimal bin number $\nu_B$.

**Step 3M** Consider the two cases $\nu_A = \nu_B$ and $\nu_A \neq \nu_B$.

**3a** For $\nu_A = \nu_B$ consider $X_A$. Determine the number of clusters $k_A$ and construct the $(d + 1) \times k_A$ modal bin matrix $\mathsf{M}_A$ of (**??**). Repeat for $X_B$ and derive the $(d + 1) \times k_B$ matrix $\mathsf{M}_B$.

**3b** If $\nu_A \neq \nu_B$, assume $\nu_A < \nu_B$ and consider $X_A$. Carry out the calculations of Step 3a first for $\nu_A$ and then for $\nu_B$ and construct two modal bin matrices for $X_A$ corresponding to the two values of $\nu$. Repeat for $X_B$.

**Step 4M** If $\nu_A = \nu_B$ in Step 3M, calculate $\Delta^{A,B}$ as in (**??**).
If $\nu_A < \nu_B$, evaluate separate $\Delta^{A,B}$-matrices for $\nu_A$ and $\nu_B$.

**Step 5M** Show suitable graphics representing the modal bin matrices and the cluster distance matrices.

**Step 6M** Quantify the dissimilarity inherent in $\Delta^{A,B}$ by applying one or more cluster difference measures $\mathcal{E}$ to $\Delta^{A,B}$.

---

#### *Appendix D*

#### *Multi-SOPHE Parameter Selection Algorithm*

---

*Multi-SOPHE Variable Selection Algorithm*

Let $X_A$ and $X_B$ denote datasets with $d$ variables. Fix an integer threshold $\theta_0 > 0$, an integer number of bins $\nu > 1$ and a distance $\Delta$.

**Step 1V** Cluster $X_A$ and $X_B$ with Multi-SOPHE and evaluate $\mathcal{E}(\Delta_d^{A,B})$, where $\Delta_d^{A,B}$ denotes the cluster distance matrix based on all $d$ variables.

**Step 2V** List all subsets with $q$ variables. For each $q$-dimensional subset restrict $X_A$ and $X_B$ to this subset. Cluster the $q$-dimensional datasets with Multi-SOPHE, calculate the resulting cluster distance matrix $\Delta_q^{A,B}$, and evaluate $\mathcal{E}(\Delta_q^{A,B})$.

**Step 3V** Repeat the cluster analysis of Step 2V for the remaining $q$-dimensional subsets and rank the subsets by their cluster difference value, starting with the largest value of $\mathcal{E}(\Delta_q^{A,B})$.

---

#### *Appendix E*

##### *Running times of SOPHE in Matlab v Python*

Running times in seconds of the SOPHE Mode and Cluster tracking algorithm applied to 14 x 10,000 cell x 5 parameter data in Python (total 18.377 sec for all 14 Subjects) and MATLAB (total 1.037 sec for all 14 Subjects) is shown below.

| | **Python** | **Matlab** |
|---|---|---|
| Subject 1 | 1.541 | 0.085 |
| Subject 2 | 1.130 | 0.081 |
| Subject 3 | 1.107 | 0.073 |
| Subject 4 | 1.697 | 0.075 |
| Subject 5 | 1.039 | 0.070 |
| Subject 6 | 1.897 | 0.083 |
| Subject 7 | 1.183 | 0.071 |
| Subject 8 | 1.073 | 0.068 |
| Subject 9 | 1.204 | 0.068 |
| Subject 10 | 1.256 | 0.075 |
| Subject 11 | 1.042 | 0.069 |
| Subject 12 | 1.272 | 0.072 |
| Subject 13 | 1.241 | 0.073 |
| Subject 14 | 1.695 | 0.073 |
| | 18.377 | 1.037 |

These running times were produced on an Lenovo Yoga Intel i7-1051OU CPU with 16.0GB RAM and 64 bit laptop.

We assume that much faster MATLAB running time is based on the fact that MATLAB is optimised for numerical computation, uses Just-In-Time compilation and has efficient memory management for large arrays and matrices.

##### Impact of full Multi-SOPHE algorithm

These running times relate to a single clustering run on a single data file which is the building block of our Multi-SOPHE algorithm. Python is an ‘interpretative language’ which can be tends to be slower in loops, and this differential in running times is compounded when we perform loops in the Multi-SOPHE parameter selection algorithm, which renders MATLAB processing as vastly superior.

*Supplementary Table S1* – Monoclonal antibodies used in this study

(a)

| **T cell panel** | **Clone** | **Fluorochrome** | **Supplier** |
| --- | --- | --- | --- |
| CD28 | CD28.2 | APC | BD |
| CD27 | M-T271 | APC-R700 | BD |
| CD62L | DREG-56 | APC-eFluor780 | eBioscience |
| CXCR3 | REA232 | Biotin | Miltenyi Biotec |
| Anti-Biotin | REA746 | VioBright 515 | Miltenyi Biotec |
| CD3 | SK7 | PerCP-Cy5.5 | BD |
| CCR6 | G034E3 | BV421 | BioLegend |
| CD49d | 9F10 | BV510 | BioLegend |
| Integrin ß7 | FIB04 | BV605 | BD |
| HLA-DR | G46-6 | BV711 | BD |
| CD127 | HIL-7R-M21 | BV786 | BD |
| CCR5 | REA245 | PE | Miltenyi Biotec |
| CXCR5 | J252D4 | PE-CF594 | BioLegend |
| CD25 | M-A251 | PE-Cy5 | BD |
| CD161 | REA631 | PE-Vio770 | Miltenyi Biotec |
| CD4 | RPA-T4 | BUV395 | BD |
| CD38 | HIT2 | BUV496 | BD |
| CD45RA | HI100 | BUV 737 | BD |
| CD8a | SK1 | BUV805 | BD |

(b)

| OX40 AIM Assay | **Clone** | **Fluorochrome** | **Supplier** |
| --- | --- | --- | --- |
| CD3 | SK7 | PerCP-Cy5.5 | BD |
| CD4 | RPA-T4 | BUV395 | BD |
| CD8a | SK1 | BUV805 | BD |
| CD45RA | HI100 | BUV 737 | BD |
| CD25 | M-A251 | BB515 | BD |
| CD134 | L106 | PE | BD |
| CD62L | DREG-56 | APC-eFluor780 | eBioscience |
| CXCR3 | REA232 | Biotin | Miltenyi Biotec |

| | | | |
|---|---|---|---|
| Anti-Biotin | REA746 | VioBright 515 | Miltenyi Biotec |
| CCR6 | G034E3 | BV421 | BioLegend |
| CD49d | 9F10 | BV510 | BioLegend |
| Integrin ß7 | FIB04 | BV605 | BD |
| CXCR5 | J252D4 | PE-CF594 | BioLegend |
| CCR5 | REA245 | PE-Vio770 | Miltenyi Biotec |

(c)

| Intracellular staining | **Clone** | **Fluoro-chrome** | **Supplier** |
|---|---|---|---|
| CD3 | SK7 | PerCP-Cy5.5 | BD |
| CD4 | RPA-T4 | BUV395 | BD |
| CD8a | SK1 | BUV805 | BD |
| CD45RA | HI100 | BUV 737 | BD |
| CD62L | DREG-56 | APC-eFluor780 | eBioscience |
| CXCR3 | REA232 | Biotin | Miltenyi Biotec |
| Anti-Biotin | REA746 | VioBright 515 | Miltenyi Biotec |
| CCR6 | G034E3 | BV421 | BioLegend |
| CD49d | 9F10 | BV510 | BioLegend |
| Integrin ß7 | FIB04 | BV605 | BD |
| CCR5 | REA245 | PE-Vio770 | Miltenyi Biotec |
| CD127 | HIL-7R-M21 | BV786 | BD |
| CD25 | M-A251 | PE-Cy5 | BD |
| Granzyme B | GB11 | AF700 | BD |
| TIA-1 | 2G9 | PE | Beckman Coulter |
| KLRG1 | 14C2A07 | APC | BioLegend |
| TCF-7 | S33-966 | AF647 | BD |
| T-bet | OA-46 | PE-CF594 | BD |

#### Figure S1 – Full gating of 18-colour flow cytometry data

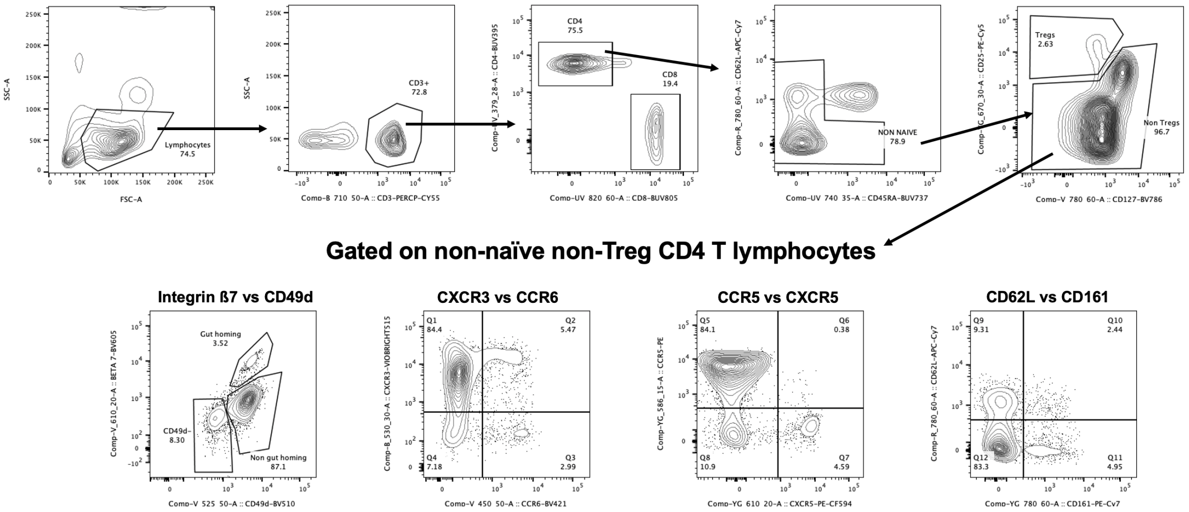

Figure S1 – Full gating of 18-colour flow cytometry data

Representative data showing gating strategy for 18 colour staining panel, from a CMV POS individual. Upper row shows gating of non-naïve non-Treg CD4+ T lymphocytes. Lower row shows bivariate plots of the gated non-naïve non-Treg CD4+ T lymphocytes, as previously described (3).
